# Heme bioavailability rather than abundance determines visceral leishmaniasis outcome

**DOI:** 10.64898/2026.11.28.769915

**Authors:** Melissa Perry, Xiaojing Yuan, Andrew Rock, Zhuoyue Yang, Hui-wang Ai, Phillip Yates, Iqbal Hamza

## Abstract

Visceral leishmaniasis (VL) is a fatal neglected tropical disease caused by the heme-auxotrophic parasite *Leishmania donovani*, but how heme dynamics at the host-pathogen interface dictate infection outcome remains unclear. Here, we show that the complementary functions of the mammalian heme importer HRG1 and its parasite homolog LHR1 establish the heme landscape at the host-pathogen interface and that heme bioavailability, not abundance, shapes parasitemia. *L. donovani* stores heme to sustain infectivity, LHR1 is required for virulence in the mammalian host, and infection disrupts canonical host heme homeostasis, redistributing HRG1 to parasite-containing vacuoles. Heme sequestration in HRG1 deficiency limits parasite survival by fostering leishmanicidal splenic inflammation rather than restricting nutrient access, whereas the labile, bioavailable heme environment of sickle cell disease markedly increases susceptibility. LHR1 haploinsufficiency reduces parasite burden, establishing parasite-intrinsic heme acquisition as the dominant driver of VL outcome and a therapeutic target that cannot be bypassed by host heme abundance.

## INTRODUCTION

Heme, an iron-containing prosthetic group of hemoglobin, cytochromes, and scores of other metalloproteins, is essential for virtually every aerobic organism. Yet, free heme is toxic as it rapidly generates reactive oxygen species and disrupts membranes, requiring tight intracellular control^1^. For most organisms, this paradox is resolved by synthesizing heme de novo and regulating its flux. But *Leishmania* spp. cannot as these parasitic protozoa are auxotrophic for heme and must scavenge it from their host ^2–4^, making heme a molecular focal point of the host-parasite interaction. Like the free-living heme auxotroph *C. elegans*^5^, which can store maternal heme to buffer fluctuations in environmental availability, *Leishmania spp.* faces the further challenge of acquiring and maintaining adequate heme stores across two chemically-distinct host environments within the insect and mammalian hosts ^4^. *Leishmania donovani*, the primary causative agent of visceral leishmaniasis (VL), exacerbates this dependency by establishing residence within the reticuloendothelial (RES) macrophages of the spleen, liver, and bone marrow^6^, precisely the cells specialized for recycling senescent red blood cells and the body’s primary sites of heme turnover^7^.

Host heme homeostasis in these macrophages is governed by the heme importer HRG1/SLC48A1^8^, which transports heme across the phagolysosomal membrane into the cytosol following erythrophagocytosis^9^. Loss of HRG1 causes excess heme to accumulate within RES tissues in the form of heme crystals called hemozoin, whose bioavailability to intracellular pathogens remains unknown ^9,10^. To exploit this heme-rich intracellular niche, *L. donovani* encodes its own heme importer, LHR1, a functional homolog of HRG1 that localizes to the parasite plasma membrane and endocytic compartments^11^. Haploinsufficiency (single knockout) of *LHR1* in *L. amazonensis*, which causes localized cutaneous leishmaniasis, reduces parasite burden ^11,12^. Whether this transporter axis shapes infection in the systemic and life-threatening visceral context, where heme availability is far greater and the stakes of host heme dysregulation are correspondingly higher, remains unknown. This question is clinically pressing as sickle cell disease (SCD), characterized by chronic hemolysis and elevated labile heme, is highly prevalent in the same sub-Saharan African, South Asian, and Brazilian populations most burdened by VL^6,13^. Still, whether this hemoglobinopathy constitutes a risk factor for more severe infection has not been examined.

Here, using genetic and cell biological perturbations of heme homeostasis in both host and parasite, we show that heme availability dictated by HRG1 and LHR1 at the host-pathogen interface is a central determinant of VL outcome. We demonstrate that *L. donovani* stores heme intracellularly, that infection drives HRG1 redistribution to parasite-containing vacuoles, and that HRG1 deficiency reduces splenic parasitemia by remodeling the inflammatory milieu of the spleen rather than by limiting nutrient heme access. We further show that the excess heme environment of SCD markedly enhances susceptibility to infection, while parasite-intrinsic LHR1-mediated heme acquisition remains indispensable for virulence regardless of host heme status. These findings establish heme acquisition as a virulence axis in VL and identify LHR1 as a prospective therapeutic target that cannot be bypassed by environmental heme abundance.

## RESULTS

### *L. donovani* stores heme to sustain growth and infectivity

*L. donovani* promastigotes exhibited a biphasic growth response to heme. Optimal growth occurred at 8 µM hemin, with progressively slower proliferation across a broad range of concentrations (0.2 to 150 µM) and a near complete growth arrest at >150 µM (**Figure 1A**). To determine whether intracellular heme levels reflected this growth profile, we quantified heme content in promastigotes grown under low (0.2 µM), basal (8 µM), and high (150 µM) heme conditions (**Figure 1B**). Although intracellular heme differed significantly across all three conditions, content was not linearly correlated with supplementation, indicating that *Leishmania* regulates heme uptake and accumulation.

**Figure 1.**
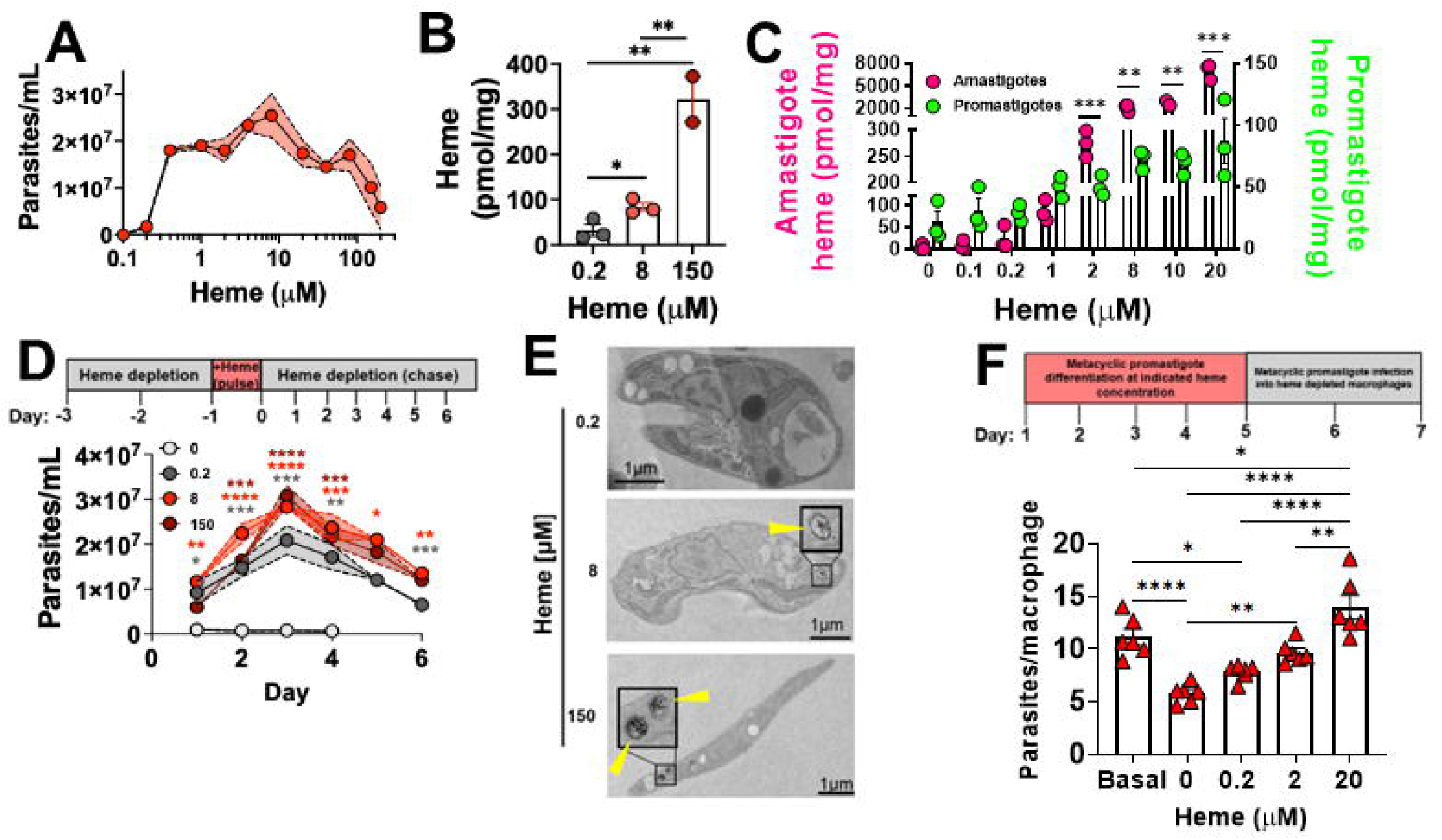
Characterization of heme-dependent growth in *Leishmania donovani*. (A) Growth curve of WT *L. donovani* promastigotes grown at various concentrations of heme. Error bars represent mean ± SEM from 3 biological replicates. (B) Heme quantifications of *L. donovani* promastigotes following 48h heme depletion and then the indicated concentration of 24h heme repletion. Heme content was normalized to mg of protein lysate. Error bars represent mean ± SEM from 3 biological replicates. *p≤0.05; ** p≤0.01; (Unpaired Student’s t test) (C) Heme quantifications of WT *L. donovani* promastigotes and amastigotes following 48h heme depletion and then the indicated 24h heme repletion. Heme content was normalized to mg of protein lysate. Error bars represent mean ± SEM from 3 biological replicates. ** p≤0.01; *** p≤0.001; (Unpaired Student’s t test). (D) Growth curve of WT *L. donovani* promastigotes grown at various concentrations of heme for 24h following a 48h heme depletion. Promastigotes were returned to heme depleted conditions and counted for 6 subsequent days. Error bars represent mean ± SEM from 3 biological replicates. *p≤0.05; ** p≤0.01; *** p≤0.001; ****p≤0.0001; (Unpaired Student’s t test with each condition compared to 0 μM heme until day 4, day 5-6 were compared to 0.2μM heme). (E) Transmission electron microscopy (TEM) of WT *L. donovani* that had been grown at various concentrations of heme for 24h following a 48h heme depletion. Parasites were returned to heme depleted conditions for 24h and then fixed and processed for TEM. (F) Intracellular parasite quantification of WT *L. donovani*. Bone marrow derived macrophages (BMDMs) on slides were infected with WT *L. donovani* at a multiplicity of infection (MOI)=5 for 48 hours. Each data point represents the average number of intracellular amastigotes per 100 bone marrow derived macrophages (BMDMs), which were counted by eye after slides were fixed and stained with DAPI. Error bars represent ± SEM of 2 technical replicates from 3 biological replicates. *p≤0.05; ** p≤0.01; *** p≤0.001; ****p≤0.0001; (Ordinary one-way ANOVA).

As heme availability differs markedly between the sandfly vector and the mammalian host^6^, we compared heme loading across parasite life stages. Axenic amastigotes accumulated significantly higher intracellular heme than promastigotes under equivalent conditions, indicating that heme homeostasis undergoes life stage-specific regulation (**Figure 1C**).

Because *C. elegans*, a heme auxotrophic animal, maintains intracellular heme reserves^5^,we asked whether protozoans also possessed similar storage capabilities. To test this, heme-depleted *L. donovani* promastigotes were transiently exposed to varying heme concentrations for 24 h before transfer to heme-deficient conditions (**Figure 1D**). Parasites pre-exposed to higher heme concentrations sustained higher growth for longer periods than those exposed to lower concentrations, consistent with mobilization of stored heme. Transmission electron microscopy revealed vesicular structures present exclusively in parasites supplemented with ≥ 8 µM heme, morphologically distinct from the electron-dense compartments observed under heme deficiency (**Figure 1E, Figure S1A**), reminiscent of the reservosomes proposed to serve as heme storage organelles in *Trypanosoma cruzi* ^14^.

To determine whether heme stores accumulated during metacyclogenesis influence infectivity (**Figure S1B**), metacyclic promastigotes were differentiated across a range of heme concentrations (0.2 to 20 µM) before infecting mouse bone marrow derived macrophages (BMDMs). Since 8 µM heme showed optimal parasite growth, we used this concentration as the basal control (**Figure 1A**). To ensure that the parasites itself was the sole source of heme, macrophages were first rendered heme-deficient by growth in heme-depleted serum together with succinyl acetone, a heme synthesis inhibitor. Parasites differentiated under higher heme conditions established significantly greater intramacrophage burden than those differentiated under heme-limiting conditions (**Figure 1F**). This difference was not attributable to defects in host cell invasion, as the numbers of parasites entering the macrophages at early timepoints were comparable regardless of heme pre-exposure (**Figure S1C**). Together, these results demonstrate that *L. donovani* infectivity is directly coupled to heme stores that accumulated prior to host cell entry.

### LHR1 is indispensable for *L. donovani* heme homeostasis and virulence

To determine whether heme-dependent growth of *L. donovani* requires the heme importer LHR1^11^, we first characterized its regulation by heme availability. *LHR1* mRNA was dramatically upregulated under heme deficiency and decreased with heme supplementation (**Figure 2A**). At the protein level, LHR1 was rapidly degraded upon heme exposure, with an apparent half-life of approximately 3.5 h at 10 µM heme (**Figure 2B**), indicating that *LHR1* is regulated by heme at both, mRNA and protein levels.

**Figure 2.**
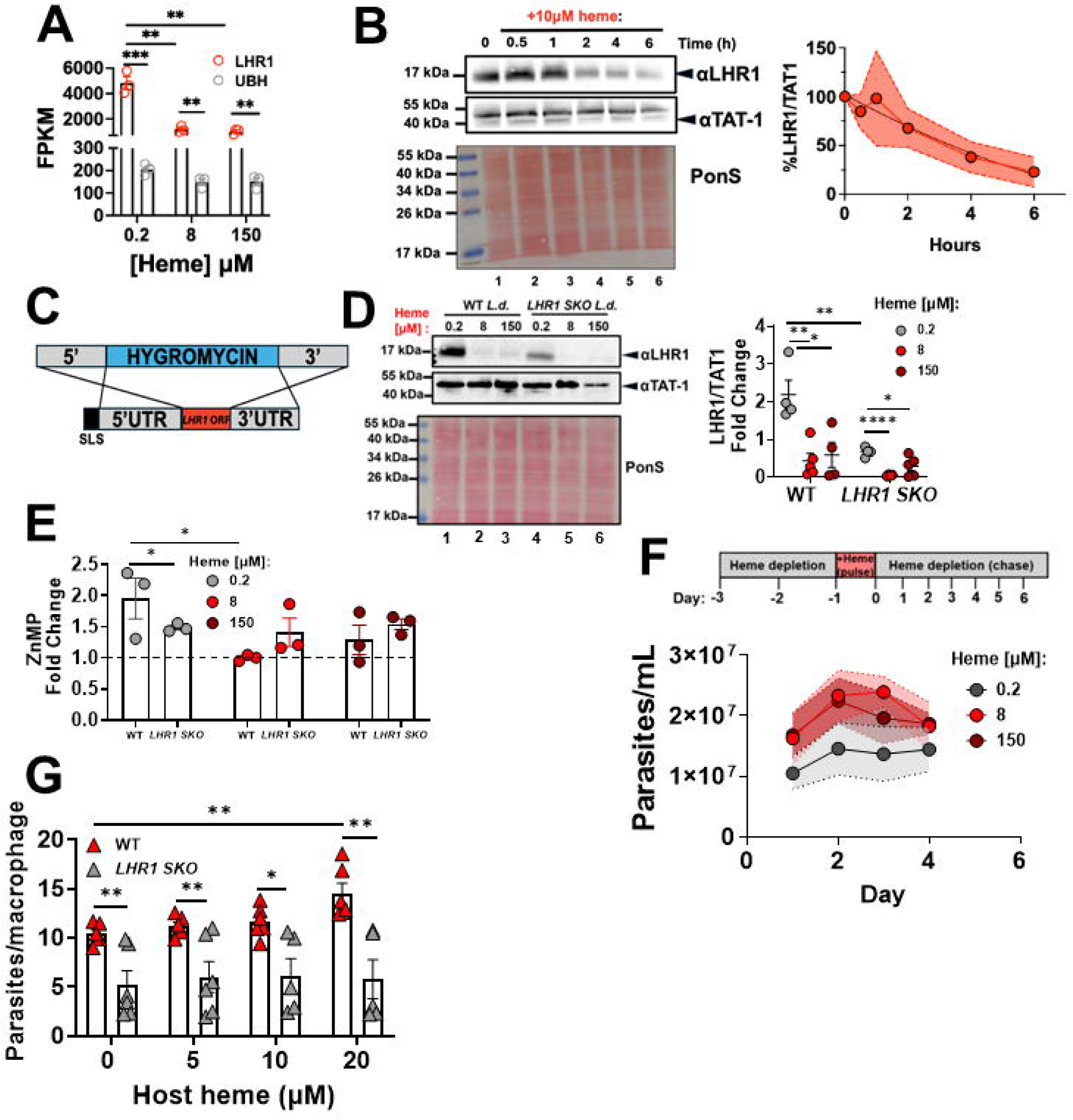
LHR1 is required for normal heme loading and parasitemia in *L. donovani*. (A) Fragments per kilobase of transcript per million mapped reads (FPKM) of LHR1 at various concentrations of heme compared to a housekeeping gene (UBH) to show heme dependent transcriptional regulation of LHR1 in *L. donovani*. Error bars represent mean ± SEM from 3 biological replicates. ** p≤0.01; *** p≤0.001 (Unpaired Student’s t test) (B) Representative immunoblot out of 4-5 biological replicates of WT *L. donovani* heme depleted for 48h then given a 10 μM heme pulse. T=0 was harvested prior to the pulse, with samples harvested at the indicated timepoints following the pulse. LHR1 levels were normalized to *Trypanosoma* anti-tubulin 1 (TAT1) as a loading control using Azure software. To determine protein half-life (%LHR1/TAT1), T=0 was set equal to 100 and a second order polynomial curve was drawn with GraphPad Prism. (C) Schematic of the construct used for generation of *LHR1 SKO L. donovani* by homologous recombination. (D) Representative immunoblot of WT and *LHR1 SKO L. donovani* heme depleted for 48h then heme repleted with the concentration of heme indicated at the top of each lane for 24 h. LHR1 levels were normalized to TAT1 as a ratio of LHR1/TAT1 using Azure software. Error bars represent mean ± SEM from 4-5 biological replicates *p≤0.05; ** p≤0.01; ****p≤0.0001; (Unpaired Student’s t test). (E) Zinc (II) Mesoporphyrin (ZnMP) quantification by flow cytometry. ZnMP positive gating was established as compared to an untreated control. Data was normalized to WT *L. donovani* at 8 μM heme set = 1. Error bars represent mean ± SEM from 3 biological replicates *p≤0.05; (Unpaired Student’s t test). (F) Growth curve of *LHR1 SKO L. donovani* promastigotes grown at various concentrations of heme for 24h following a 48h heme depletion. Promastigotes were returned to heme depleted conditions and counted for 4 subsequent days. Error bars represent mean ± SEM from 3 biological replicates. (G) Intracellular parasite quantification of BMDMs grown at various concentrations of heme and infected with WT and *LHR1 SKO* metacyclic promastigotes for 48 hours (MOI=5) show reduced parasitemia irrespective of host heme status in cells infected with *LHR1 SKO.* Error bars represent mean ± SEM from 1-2 technical replicates from 3 biological replicates *p≤0.05; ** p≤0.01; (Unpaired Student’s t test)

To define the functional role of *LHR1* in heme homeostasis, we attempted to generate a null mutant by homologous recombination (**Figure 2C**). While single allele deletion (*LHR1 SKO*) yielded viable parasites, deletion of the second allele was lethal as double knock out (DKO) colonies were obtained but could not grow, underscoring the essentiality of LHR1-mediated heme import for parasite survival. *LHR1 SKO* parasites retained heme responsive regulation of the remaining *LHR1* allele but expressed substantially less LHR1 protein across heme conditions (**Figure 2D**). *LHR1 SKO* promastigotes took up less fluorescent heme analog ZnMP than WT parasites indicating impaired heme accumulation (**Figure 2E**). They also sustained growth in heme-deficient conditions for a shorter duration and at lower rates than WT (**Figure 2F** versus **Figure 1D)**.

Reduced heme import in *LHR1 SKO* parasites translated directly into diminished fitness within host niches. In mouse BMDMs infected with WT metacyclics differentiated under basal conditions, increasing host heme availability enhanced intramacrophage burden. However, *LHR1 SKO* parasites, which were differentiated under the same conditions, showed reduced burden across all heme concentrations tested, demonstrating that partial loss of *LHR1* cannot be compensated by excess host heme (**Figure 2G**). *LHR1 SKO* axenic amastigotes, by contrast, showed no apparent differences in total heme accumulation or growth compared to WT, indicating that the haploinsufficiency is exacerbated in host macrophages but can be overcome by nutritional heme supplementation when grown axenically (**Figure S2**).

### Infection overrides host heme homeostasis and repositions HRG1 to the host-parasite interface

Given that *L. donovani* resides in the major heme-iron recycling centers of the body, we asked whether infection alters macrophage heme homeostasis. Infection with either WT or *LHR1 SKO* parasites significantly reduced intracellular heme in BMDMs across all heme conditions (**Figure 3A**), consistent with prior observations that *L. donovani* infection upregulates the heme-degrading enzyme HO-1 in macrophage cell lines^15,16^. Under normal conditions, both the phagolysosomal heme transporter HRG1 and HO-1 are induced by heme in a concentration-dependent manner^9,10,17^. Strikingly, infection with *L. donovani* induced both proteins even under heme-deficient conditions, demonstrating that the parasite overrides canonical heme-dependent regulation of the host heme homeostatic machinery (**Figure 3B**).

**Figure 3.**
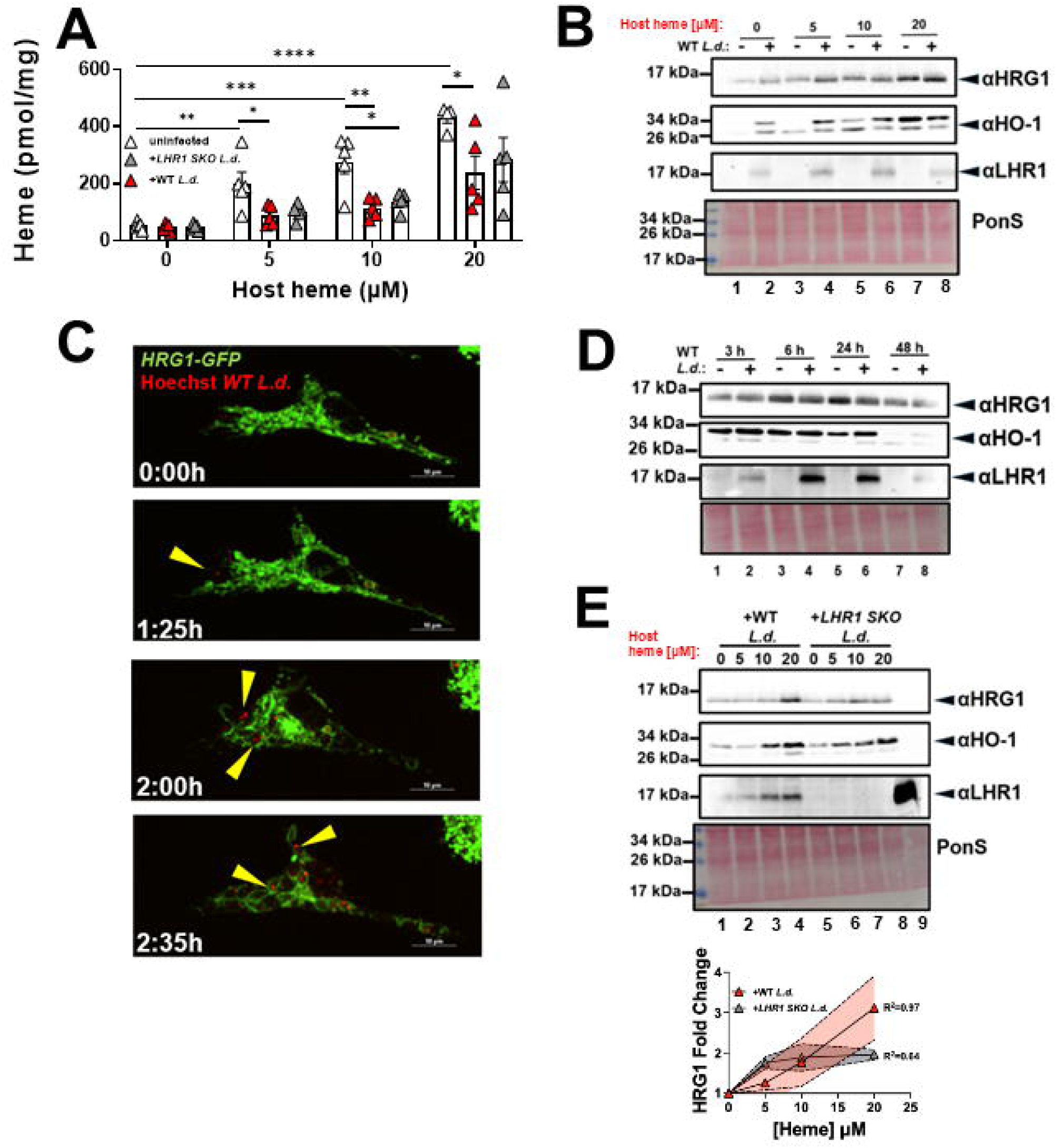
Host heme homeostasis is altered in response to infection with *L. donovani in cellula*. (A) Heme quantifications of WT BMDMs infected with WT and *LHR1 SKO L. donovani* 24 hours post infection indicating that heme homeostasis is altered in response to infection. Error bars represent mean ± SEM from 3-5 biological replicates. *p≤0.05; ** p≤0.01; *** p≤0.001; ****p≤0.0001 (Unpaired Student’s t test). (B) Representative immunoblot out of 3 biological replicates of BMDMs grown in heme depleted conditions and supplemented with various concentrations of heme and 250 μM succinyl acetone infected with WT *L. donovani* for 24 hours show increased HRG1 and HO-1 protein abundance in response to infection. Uninfected controls were harvested in parallel for comparison. (C) Time-lapse images of *Rosa HRG1-GFP* BMDMs acquired in live cells by spinning disk confocal microscopy. Hoechst 3343 stained parasites were pseudo-colored red using Nikon NIS Elements software. Scale bars = 10 μm. (D) Representative immunoblot out of 5 biological replicates of BMDMs grown in basal conditions and infected with WT *L. donovani* for the indicated amount of time at the top of each lane. Uninfected controls were harvested in parallel for comparison. (E) Representative immunoblot out of 3 biological replicates of BMDMs grown under heme depleted conditions and supplemented various concentrations of heme and 250 μM succinyl acetone infected with WT and *LHR1 SKO L. donovani* reveal differential regulation of HRG1 and LHR1 dependent on parasite genotype. Using Azure quantification software, the regulation of HRG1 in response to infection was represented as a function of slope with 0 μM set equal to 1. Error bars represent mean ± SEM from 3 biological replicates. WT promastigotes grown in heme deficiency were used in lane 9 as a positive control for LHR1.

To define the subcellular localization of HRG1 during infection, we performed live-cell imaging in BMDMs derived from *HRG1-GFP* mice ^18^. In uninfected macrophages, HRG1-GFP displayed typical endolysosomal distribution, but upon *L. donovani* infection it redistributed to membranes enclosing intracellular parasites, consistent with recruitment to parasitophorous vacuoles (PVs) ^19^(**Figure 3C**). Similar recruitment was seen in macrophages infected with *LHR1-SKO*, indicating a potentially host-mediated mechanism (**Figure S3**). This repositioning of the host heme importer to the parasite-containing PV places HRG1 at the precise site of host-parasite heme competition, suggesting that the host cell may actively redirect its heme transport machinery to the infection interface.

To characterize LHR1 dynamics at the host-pathogen interface, we examined its regulation during intramacrophage infection. LHR1 protein was barely detectable at 3 h post-infection (hpi), peaked between 6 and 24 hpi, and declined by 48 hpi (**Figure 3D**). While LHR1 abundance was inversely correlated with heme availability in promastigotes (**Figure 2D**), intramacrophage LHR1, by contrast, increased in WT-infected BMDMs supplemented with heme, but was nearly undetectable in *LHR1 SKO*-infected cells (**Figure 3E**). Infection with either WT or *LHR1 SKO* parasites reduced host heme levels (**Figure 3A**), yet HRG1 expression remained linearly correlated with heme loading in WT-infected macrophages, as in uninfected cells. This relationship was lost in *LHR1 SKO*-infected macrophages, where HRG1 levels instead plateaued (**Figure 3E**). These observations suggest that WT parasites offset the expected HRG1 decline that accompanies reduced host heme during infection through an LHR1-dependent mechanism, revealing that LHR1’s status is associated with the HRG1’s response. The reduced LHR1 abundance in *LHR1 SKO*-infected cells is not simply a byproduct of lower parasitemia, since at no added heme (0 µM), when parasitemia is low, WT LHR1 remains detectable. Together, these results indicate the regulation of LHR1 is remodeled upon entry into the host cell environment and is coupled to the HRG1 response.

### HRG1 deficiency restricts *L. donovani* infection through inflammation

Having established that increased host heme availability enhances intracellular parasite fitness *in cellula* (**Figure 2G**), we next asked if host heme status influences parasitemia *in vivo*. We leveraged *HRG1^−/−^* mice, which accumulate excess lysosomal heme in RES tissues and form heme crystals called hemozoin ^10^. At 6 weeks post infection (wpi), both WT and *HRG1^−/−^* mice developed comparable splenomegaly and hematological changes (**Supplemental Table 1**), yet *HRG1^−/−^* mice exhibited significantly reduced splenic parasite burden, while hepatic parasitemia was unchanged (**Figure 4A, Figure S4A**). Splenic heme increased in both genotypes post infection (**Figure 4B, Figure S4B**). These findings were unexpected as rather than providing a nutritional advantage to a heme-auxotrophic parasite, excess host heme restricted infection in a tissue-specific manner, pointing to a more complex relationship between host heme status and parasite survival than simple nutrient availability would predict.

**Figure 4.**
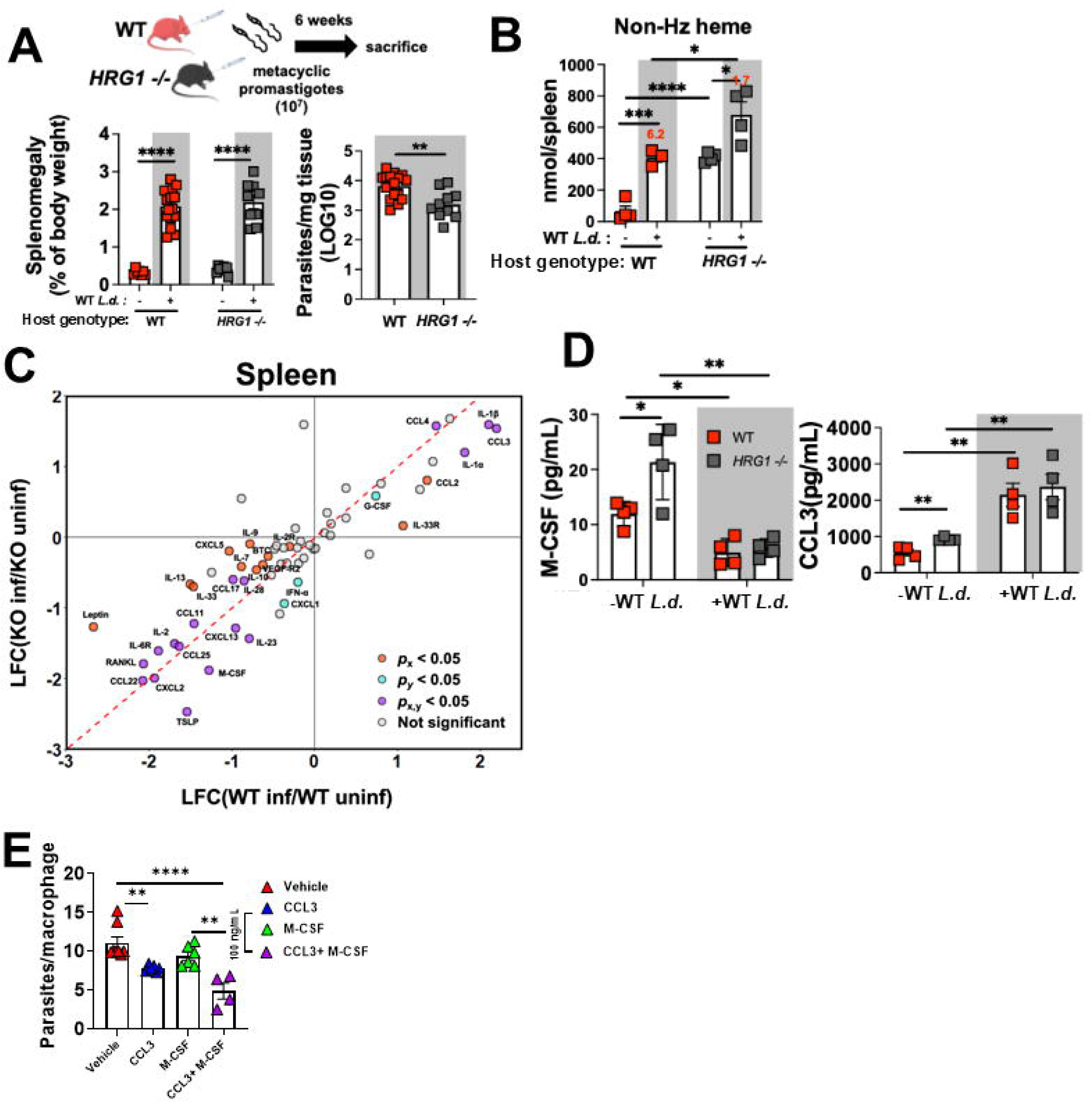
*HRG1 ^−/−^* mice show reduced splenic parasitemia. (A) Schematic of infection models in mice. WT (in red) and *HRG1 ^−/−^* (in black) injected with 10^7^ metacyclic promastigotes or 100 μL of saline. Left, the percentage of spleen weight as normalized to body weight of WT and *HRG1 ^−/−^* mice in both infected and uninfected controls. Right, parasite load as determined by genomic DNA qPCR of *Leishmania* ubiquitin hydrolase (UBH) and normalized to spleen weight showed reduced parasitemia in *HRG1 ^−/−^* spleens. Error bars represent mean ± SEM from 5-16 biological replicates. *p≤0.05; ** p≤0.01; *** p≤0.001 (Unpaired Student’s t test) (B) Measurement of splenic heme by spectrophotometric quantification, Hz= hemozoin. Red numbers indicate fold change over genotype specific uninfected control. Error bars represent mean ± SEM from 4 biological replicates. *p≤0.05; ** p≤0.01; *** p≤0.001 (Unpaired Student’s t test) (C) Representation of 64-plex cytokine analysis in the spleen comparing the log fold change of cytokines between uninfected and infected WT spleens (X axis) to the log fold change of cytokines between uninfected and infected *HRG1 ^−/−^* spleens, as represented by the average of 4 biological replicates per condition. (D) Raw values of individual analytes from 64-plex cytokine analysis in the spleen. Error bars represent mean ± SEM from 4 biological replicates. *p≤0.05; ** p≤0.01; *** p≤0.001 (Unpaired Student’s t test) (E) Intracellular parasite quantification of BMDMs pretreated with 100 ng/mL of CCL3, MCS-F, or vehicle (0.1% BSA in DPBS) for 6 hours and then infected with WT *L. donovani* for 48 h shows leishmaniacidal effects. Error bars represent mean ± SEM of 1-2 technical replicates from 2-3 biological replicates ** p≤0.01; (Unpaired Student’s t test).

Given that excess heme can function as a pro-inflammatory alarmin^20^, we asked whether the elevated heme levels in *HRG1^−/−^* spleens reshape the local immune environment. Cytokine profiling revealed significant differences between genotypes at baseline and following infection (**Figure 4C, Supplemental Table 2, Figure S4C**), with *HRG1^−/−^* spleens showing elevated levels of macrophage inflammatory protein-1 alpha (CCL3) and macrophage colony stimulating factor (M-CSF) (**Figure 4D**). Consistent with this, pre-incubation of BMDMs with M-CSF, CCL3 or both reduced intramacrophage parasite numbers (**Figure 4E**). As both cytokines have established roles in macrophage recruitment and leishmanicidal activity ^21–23^, these results suggest that chronic heme accumulation in *HRG1^−/−^* tissues fosters a splenic inflammatory environment that is less permissive to parasite survival instead of providing a nutritional advantage.

### Sickle cell disease profoundly enhances susceptibility to visceral leishmaniasis

To assess the impact of heme bioavailability on infection, we utilized the Townes sickle mouse model, which phenotypically mirrors human sickle cell disease (SCD) ^24^. Unlike *HRG1^−/−^* mice, where excess heme is sequestered either within the endolysosomal compartments or hemozoin crystals and thus largely inaccessible to the parasite, the Townes model generates labile heme through chronic hemolysis and elevated circulating heme.

To track infection longitudinally and noninvasively, we generated a bioluminescent *L. donovani* reporter strain expressing an ATP-independent bioluminescent reporter (BREP)^25^, which unlike conventional firefly luciferase does not deplete intracellular ATP^26^ (**Figure 5A, Figure S5A**). The transgene was stably integrated into the ribosomal RNA locus and uses the synthetic substrate 8pyDTZ to produce a strong, quantifiable signal suitable for deep tissue imaging^27^. *L.d. BREP* is expressed across all parasite life stages (**Figure 5B**), maintains heme-dependent regulation of LHR1 (**Figure S5B**), and although shows a modest attenuation in virulence relative to WT parasites (**Figure S5C**), its high signal-to-noise ratio makes it well-suited for quantitative *in vivo* imaging (**Figure S5A**). Longitudinal imaging revealed significantly elevated bioluminescent signal in both spleen and liver of homozygous SCD mice (S/S) compared to sickle carriers (A/S) or WT (A/A) littermates, indicating markedly increased parasite burden across visceral organs (**Figure 5C**).

**Figure 5.**
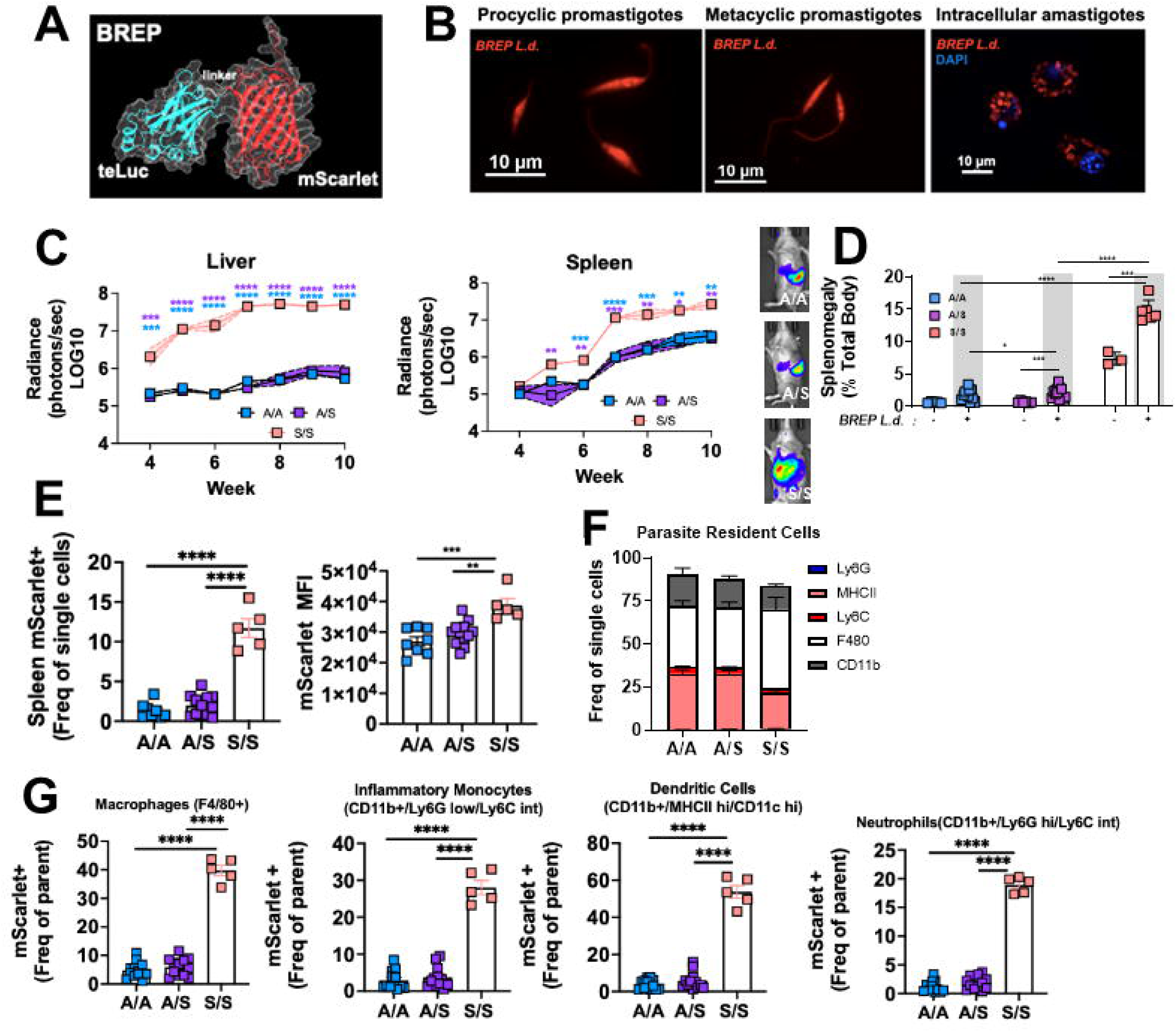
Sickle cell disease exacerbates pathology during VL. (A) Model of BREP protein showing ATP-independent bioluminescence domain with a short linker fused to mScarlet domain. (B) Confocal microscopy of *BREP L. donovani* procyclic promastigotes, metacyclic promastigotes, and intracellular amastigotes confirming its expression at all parasite life stages. Scale bars = 10 μm. (C) Quantification of regions of interest (ROI) from *in vivo* imaging following administration of DTZ-PEG10K as a BRET donor. ROI size was kept consistent each week. Error bars represent mean ± SEM from 4-5 biological replicates. *p≤0.05; ** p≤0.01; *** p≤0.001; ****p≤0.0001; (Unpaired Student’s t test). Significance represented is compared to S/S. (D) Spleen mass at 10 weeks post infection with *BREP L. donovani* and uninfected controlsas indicated by the percentage of spleen weight divided by the body weight. Error bars represent mean ± SEM from 3-13biological replicates. *p≤0.05; ** p≤0.01; *** p≤0.001; ****p≤0.0001; (Unpaired Student’s t test). (E) Flow cytometry analysis of the proportion and mean fluorescence intensity (MFI) of parasite containing cells in the single cell population of the spleen using the mScarlet on the *BREP L. donovani* reporter as a readout. Gate was drawn based on uninfected controls. Error bars represent mean ± SEM from 5-12 biological replicates; ****p≤0.0001; (Unpaired Student’s t test). (F) Surface marker-based immunophenotyping of parasite containing (mScarlet positive) cells by flow cytometry using Ly6G, MHCII, Ly6C, F4/80, and Cd11b antibodies. (G) Percentage of infected cells (as represented by mScarlet positive) in each of the myeloid populations (neutrophils, inflammatory monocytes, macrophages, and dendritic cells. Detailed gating strategy in Figure S4D. Error bars represent mean ± SEM from 3-13biological replicates. *p≤0.05; ** p≤0.01; *** p≤0.001; ****p≤0.0001; (Unpaired Student’s t test).

Infection dramatically exacerbated splenomegaly in S/S mice, with spleens reaching approximately 15% of total body weight (**Figure 5D**). Flow cytometry revealed both a higher frequency of infected cells and greater parasite burden per cell in S/S mice (**Figure 5E, Figure S5D**), with expanded infection across multiple splenic myeloid populations, particularly F4/80+ macrophages (**Figure 5F**, **5G**). The heme-rich, immunologically dysregulated environment of SCD thus creates a highly permissive niche for parasite expansion that extended well beyond the macrophage compartment.

### Host heme abundance cannot rescue the fitness cost of LHR1 loss

To mechanistically assess the contribution of LHR1 versus HRG1 heme acquisition during infection, we infected WT and *HRG1^−/−^* BMDMs with WT and *LHR1 SKO* parasites. Under heme-deficient conditions, WT *L. donovani* exhibited significantly higher parasitemia in *HRG1 ^−/−^* than WT BMDMs after 24 h (**Figure 6A**). *LHR1 SKO* parasites, by contrast, remained attenuated despite increased host heme availability, whether achieved genetically in *HRG1^−/−^* BMDMs or nutritionally through supplementation with heme or oxidized RBCs (**Figure 6A**). Similar results were observed *in vivo* as *LHR1 SKO* infection resulted in significantly reduced splenomegaly and parasite burden compared to WT parasites at 6 wpi regardless of host genotype (**Figure 6B**). Strikingly, *LHR1 SKO* parasites reached their lowest parasitemia in *HRG1^−/−^* mice, demonstrating that host heme abundance cannot compensate for impaired LHR1.

**Figure 6.**
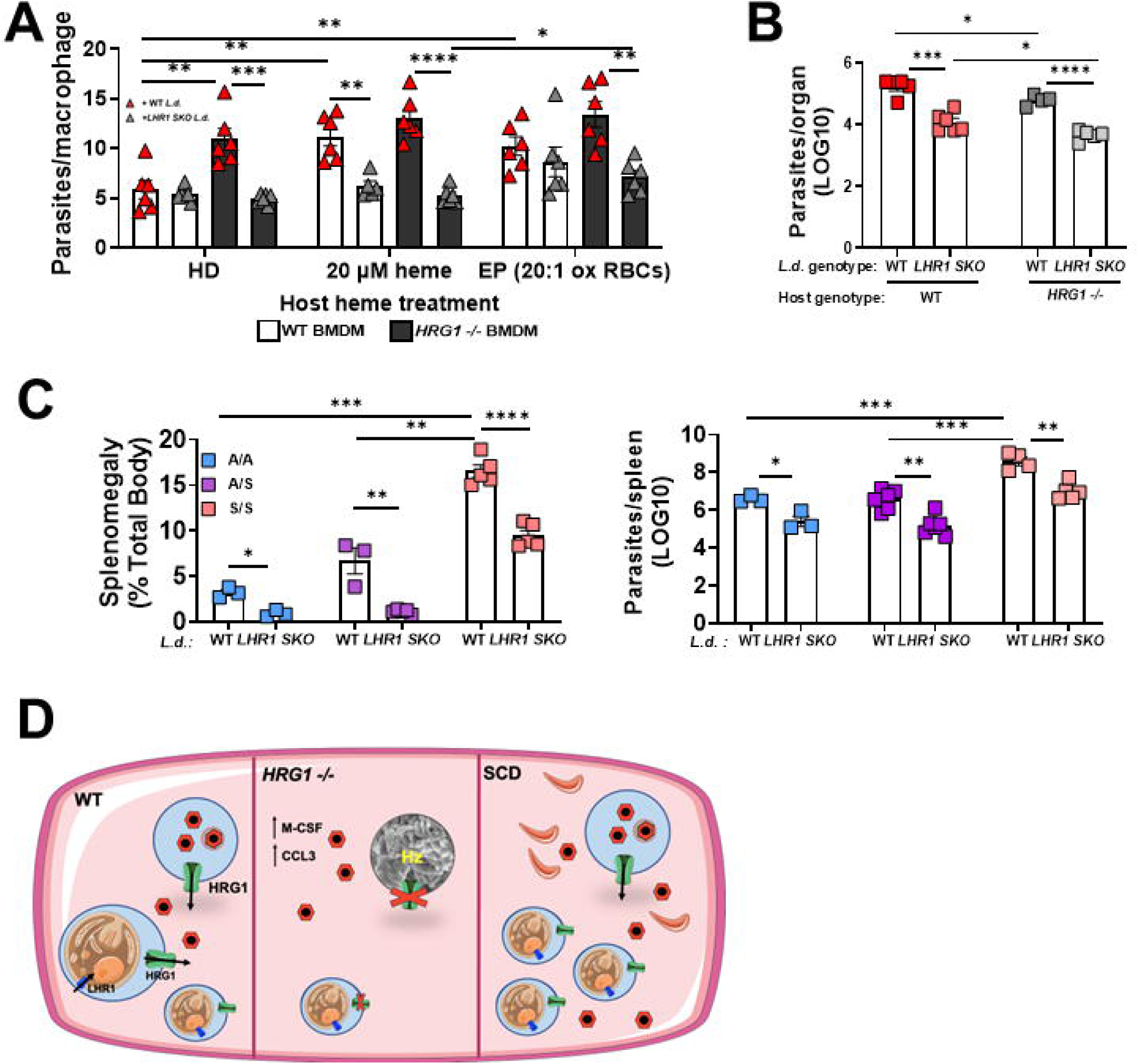
*LHR1 SKO* virulence defects cannot be rescued irrespective of host heme status. (A) Intracellular parasite quantification of WT and *HRG1 ^−/−^* BMDMs grown at various concentrations of heme for 24 h or supplemented with oxidized RBCs at a ratio of 20 RBCs:1 macrophage for 90 minutes as previously described ^9^ and infected with WT and *LHR1 SKO* metacyclic promastigotes for 24 hours (MOI=5). Error bars represent mean ± SEM of 1-2 technical replicates from 3 biological replicates *p≤0.05; ** p≤0.01; *** p≤0.001, ****p≤0.0001 (Unpaired Student’s t test). (B) Parasite load as determined by genomic DNA qPCR of *Leishmania* ubiquitin hydrolase (UBH) and normalized to whole spleen in WT and *HRG1 ^−/−^* mice infected with WT and *LHR1 SKO* parasites for 6 weeks. Error bars represent mean ± SEM from 4-5 biological replicates *p≤0.05; *** p≤0.001; ****p≤0.0001; (Unpaired Student’s t test). (C) The percentage of spleen weight normalized to body weight of Towne’s mice in both WT and *LHR1 SKO* infected and uninfected controls. Parasite load as determined by genomic DNA qPCR of *Leishmania* ubiquitin hydrolase (UBH) and normalized to whole spleen in mice infected with WT and *LHR1 SKO* parasites for 6 weeks. Error bars represent mean ± SEM from 3-5 biological replicates *p≤0.05; *** p≤0.001; ****p≤0.0001; (Unpaired Student’s t test). (D) Proposed model of impact on host heme status *in vivo* on VL

To confirm that the observed phenotypes were specifically attributable to *LHR1* loss, we used two orthogonal approaches. In the first, the hygromycin resistance cassette within the *LHR1 SKO* locus was replaced with a WT *LHR1-mNeonGreen* cassette (**Figure S6A**). Successful recombination was confirmed by mNeonGreen fluorescence, puromycin resistance, and hygromycin sensitivity. Infection with this rescue strain restored both splenomegaly and parasitemia relative to *LHR1 SKO* parasites (**Figure S6A**). In the second, a WT *LHR1-T2A-mScarlet* transgene was recombined into the ribosomal RNA locus for constitutive expression in the *LHR1 SKO* background (**Figure S6B**). Infection with these mScarlet-positive recombinants likewise restored splenomegaly (**Figure S6B**). These independent rescue approaches confirm that *LHR1* loss is directly responsible for the virulence defects observed in the SKO parasites.

Given the increased susceptibility of S/S mice to infection, we hypothesized that a heme-rich, highly permissive host might rescue the fitness defects in parasite heme acquisition. We infected Townes mice with *LHR1 SKO* parasites, and across all host genotypes, *LHR1 SKO* infection resulted in reduced splenomegaly and splenic parasitemia relative to WT parasites (**Figure 6C**). Even in the most vulnerable host tested, neither elevated labile heme nor systemic immune dysfunction was sufficient to compensate for impaired LHR1-mediated heme import. Taken together with the *HRG1^−/−^* data, these results establish a unifying principle that regardless of host heme status, haplosufficiency of LHR1 is the primary determinant of *L. donovani* fitness *in vivo*, and it cannot be bypassed by host heme abundance.

## DISCUSSION

Most studies of nutritional immunity focus on a single side of the host-pathogen interface, interrogating either the host’s nutrient sequestration strategies or the pathogen’s acquisition mechanisms^28,29^. Here, we reveal host and parasite heme importers operate as determinants of the nutritional environment encountered by *L. donovani* during VL. Mammalian HRG1 and LHR1 establish a nutritional heme landscape that determines the course of VL. Given their localization, these heme importers are functioning on opposite sides of the PV. The HRG1-LHR1 axis represents a molecularly tractable example of nutritional tug-of-war in which host and parasite employ structurally-related importers for the same substrate, making heme homeostasis a contested interface rather than a unidirectional host defense.

*L. donovani* has evolved a sophisticated strategy to navigate the extremes of heme availability it encounters across its life cycle ^30^. Parasites maintain a narrow optimal heme range, with both deficiency and excess impairing proliferation, consistent with heme’s dual role as an indispensable cofactor and a source of oxidative toxicity^31,32^. To buffer the dramatic fluctuations in heme availability between the sandfly vector, which takes a blood meal only every 5 to 6 days ^30^, and the heme-rich RES macrophage environment of the mammalian host^33^, *L. donovani* stores heme intracellularly in vesicular compartments reminiscent of the reservosomes described in *Trypanosoma cruzi*^14,34^. This capacity for heme storage is not merely a passive buffering mechanism as pre-loaded heme stores directly enhance infectivity upon macrophage entry, and amastigotes accumulate substantially more heme than promastigotes, indicating that heme transport is actively upregulated as the parasite transitions to the intramacrophage niche. Together, these findings position heme storage and life stage-specific heme loading as integral components of *L. donovani* virulence strategy.

Although LHR1-dependent heme uptake and its contribution to *Leishmania* virulence have been established in cutaneous infection models, our findings reveal that LHR1 remains a limiting determinant of parasite fitness across the physiologically distinct heme environments encountered during VL. LHR1 is regulated at both the mRNA abundance and post-translational levels in a heme-dependent manner in promastigotes, but this relationship is reversed in the intramacrophage environment, where LHR1 abundance increases with host heme availability. This host-dependent reversal of LHR1 regulation, together with the observation that HRG1 levels plateau in macrophages infected with *LHR1 SKO* parasites, indicates that parasite heme acquisition machinery is associated with remodeling of the host heme response. Partial loss of *LHR1* reduces parasite fitness across every context tested, including BMDMs and mouse models, and critically, this fitness defect cannot be rescued by increasing host heme availability. Unlike the conditional virulence attenuation seen when other nutrient transporters are disrupted, such as the rescue of *Yersinia pestis* ZnuABC mutants by zinc supplementation^35^, *LHR1 SKO* parasites remain compromised regardless of environmental heme abundance, establishing that parasite-intrinsic heme uptake capacity, not the surrounding heme concentration, sets the threshold for *L. donovani* virulence.

Infection reshapes the nutritional landscape by actively remodeling host heme homeostasis. *L. donovani* overrides the canonical heme-dependent induction of both HRG1 and HO-1, depleting total macrophage heme content, while HRG1 itself redistributes from an endolysosomal pattern to membranes enclosing PVs. Whether this redistribution reflects a host defense response aimed at restricting heme availability at the vacuolar membrane, or a parasite-driven repositioning that facilitates heme access, remains to be determined. Given that HRG1 contains tyrosine and di-leucine based sorting signals^8,36^, and its established role of heme transport from acidic compartments into the cytosol^8^, its redistribution to the PV membrane positions this compartment as a potential site where host heme trafficking and parasite heme acquisition intersect.

The contrasting outcomes of infection in *HRG1^−/−^* deficiency and sickle cell disease resolve what would otherwise appear to be a paradox. Both conditions elevate host heme, yet they have opposing effects on infection. *HRG1^−/−^* mice exhibited reduced splenic parasitemia despite accumulating over 10-fold more heme in RES tissues than WT animals. This restriction is not explained by hemozoin utilization, as levels did not differ between genotypes during infection. Instead, *HRG1^−/−^* spleens are characterized by elevated CCL3 and M-CSF at baseline, cytokines with established leishmanicidal activity^21–23^, indicating that chronic heme accumulation reshaped the splenic immune environment in a manner that is less permissive to parasite survival. In sickle cell disease, by contrast, chronic hemolysis generates a pool of circulating labile heme that is bioavailable rather than sequestered, and this heme-replete, immunologically dysregulated environment dramatically enhances parasite expansion across multiple splenic myeloid populations. The resolution of this paradox lies not in how much heme is present, but in where it is and whether it is accessible. These findings suggest that the consequences of elevated host heme depend not simply on its abundance, but its compartmentalization and accessibility to the parasite. Heme sequestered within lysosomal compartments and hemozoin is unlikely to provide the same nutritional advantage as labile heme generated through chronic hemolysis. Thus, heme bioavailability, rather than total heme abundance, dictates parasite fitness.

Our findings carry direct translational implications. Regions with the highest burden of sickle cell disease, including sub-Saharan Africa, Brazil, and parts of India, substantially overlap with areas endemic for VL^6,13^. Although clinical data directly linking hemoglobinopathy status to VL severity remains limited, our results raise the possibility that sickle cell trait and disease may influence susceptibility to VL in endemic populations, warranting prospective epidemiological investigation. From a therapeutic standpoint, LHR1 emerges as an attractive drug target as it is essential for parasite survival, absent from the mammalian genome, and its disruption reduces virulence across both mammalian and insect hosts ^37^. Critically, LHR1-directed therapeutic strategies may retain efficacy across diverse host heme statuses, including in the heme-rich environment of hemoglobinopathy patients or in immunocompromised individuals, settings where conventional anti-leishmanial therapies can fail. Targeting the parasite’s heme acquisition machinery thus offers a therapeutic angle that the parasite cannot bypass by exploiting host nutrient abundance.

## Resource Availability

### Lead contact

Requests for further information and resources should be directed to and will be fulfilled by the lead contact Iqbal Hamza

### Materials availability

Reagents used in this study are listed in the key resources table. Reagents generated in our laboratory in this study or previous studies are available upon request.

### Data and code availability

Any additional information required to reanalyze the data reported in this paper is available from the lead contact upon request.

## Acknowledgments

We thank David Bodine for mice strains; David Sacks for Leishmania strains; Keith Gull for the TAT-1 antibodies. We thank Maya Shepardson and Tamika Samuel for their work establishing *L. donovani* in the lab and for the initial *LHR1 SKO* strain. We thank the University of Maryland Baltimroe School of Medicine Center for Innovative Biomedical Resources, Confocal Microscopy Core, Flow Cytometry Core, and Electron Microscopy Core. Work done at the flow cytometry core was supported by funds through the Maryland Department of Health’s Cigarette Restitution Fund Program and by funds through the National Cancer Institute - Cancer Center Support Grant (CCSG) - P30CA134274. This work was funded partly by the National Institutes of Health (DK125740 and DK134583).

## Contributions

I.H. and M.P. conceived the study, designed the experiments, interpreted the data, and wrote the manuscript. M.P. and Z.Y. performed experiments. A.R. bred, genotyped, and maintained mouse colonies. X.Y. participated in analysis of the data. H.A. and P.Y. provided reagents. All authors read and approved the manuscript.

## STAR Methods

### Parasite culture

The *L. donovani* 1S2D strain (MHOM/SD/62/1S-cl2D), was provided by Dr. David Sacks (Laboratory of Parasitic Diseases, NIAID, NIH). Promastigotes were cultured at 26°C in promastigote growth media (PGM): 20% HI-FBS (GeminiBio), 100 mM Adenine (Acros Organics) in 50 mM HEPES (Fisher Bioreagents) pH 7.4, 7.6 μM hemin (Frontier Scientific) in 50% triethanolamine (Sigma), 1% penicillin-streptomycin-glutamine (Gibco), 0.0002% Biopterin (Sigma) in 0.01M NaOH (Fisher Bioreagents), 0.0001% Biotin (Sigma) in 95% EtOH, and 10% M199 Earle’s salts (Gibco).

Axenic amastigotes were differentiated as previously described^39^. Briefly, log stage promastigotes were seeded at 3 × 10^7^ parasites/mL at 26°C for 24 hours. After 24 hours the parasites were transferred to 37°C without CO2 for 24 hours. Parasites were then centrifuged at 1,500 x g for 10 minutes and resuspended in amastigote growth media: 3.8 μM hemin in 0.2 M NaOH, 40% Succinate Buffer pH 4.5 (0.2M Succinate Acid (Avantor), 0.2M NaOH), 10 mM Adenine in dH_2_O, 0.25% Glucose (Fisher Chemicals), 0.5% Trypticase (BD), 20% HI-FBS, 1% penicillin-streptomycin-glutamine, and 10% M199 Earle’s salts. Parasites were grown at 37°C, 5% CO2 for 48 hours, then split again. Amastigotes were then subjected to treatment or harvested.

### Heme dependent growth curves

Promastigotes were seeded at 10^4^ parasites/mL in heme depleted promastigote media (HD-PGM), which has the same media components as PGM but contains no hemin and replaces HI-FBS for HI-heme depleted FBS. Heme depleted FBS was prepared by treating heat inactivated FBS with 10 mM ascorbic acid for 6 hours, which was verified by measuring the optical absorbance at 405 nm. Serum was then dialyzed in PBS overnight and filter sterilized. After promastigotes were grown in heme depleted media for 48 hours, hemin dissolved in DMSO (Sigma Aldrich) was supplemented to the cultures. Pulse chase experiments with promastigotes were performed in a similar way, in which 10^6^ parasites/mL were seeded in heme depleted media for 48 hours. Heme supplementation was performed for 24 hours, after which promastigotes were spun down at 1500G, washed 2X, and returned to fresh HD-PGM. A small aliquot to determine parasite growth was taken daily from the cultures, which were fixed in 4% paraformaldehyde (PFA, Electron Microscopy Sciences) and counted by eye on a hemocytometer.

### Transmission Electron Microscopy

*Leishmania donovani* promastigotes in suspension were gently centrifuged to form a loose pellet and resuspended in EM fixative (2% paraformaldehyde and 2.5% glutaraldehyde in 0.1 M sodium cacodylate buffer) for 2 hours at room temperature. After primary fixation, cells were again pelleted and resuspended in warm 5% low-melting-point agarose. The agar was allowed to solidify at 4 °C and agar blocks containing embedded cells were cut into 1 mm3 blocks and placed back into fixative at 4 °C overnight. Fixed agar blocks were rinsed seven times in 0.1 M cacodylate buffer and post-fixed in 1% osmium tetroxide containing 1% potassium ferricyanide in the same buffer for 2 hours at room temperature. Samples were then rinsed five times in cacodylate buffer, stained en bloc with 1% uranyl acetate, and dehydrated through a graded ethanol series. Dehydration was followed by three exchanges of propylene oxide, followed by infiltration with a graded series of Embed 812 resin and propylene oxide. Cells were embedded in Embed 812 resin and polymerized at 60°C for 48 hours. Ultrathin sections (60–90 nm) were cut using a Leica UC7 ultramicrotome equipped with a 45° DiATOME diamond knife and collected onto 200 mesh copper TEM grids. Sections were imaged at 80 kV using Hitachi 7800 transmission electron microscope (Hitachi High-Tech, Tokyo, Japan).

### Mammalian culture

Bone marrow derived macrophages (BMDMs) were obtained by flushing both femurs and tibias from mice with differentiation media (20% HI-FBS, 20% L929-conditioned media, 1% penicillin-streptomycin-glutamine, and RPMI 1640 (Gibco)). After 7 days, BMDMs were seeded at 10^6^ cells/mL in 10 cm dishes for immunoblots or heme measurements, or 2×10^5^ cells/well in 12 well plates on coverslips for parasite burden quantifications. For experiments in which heme levels were controlled, BMDMs were treated with heme depleted media (20% HD-HI FBS, 1% PSG, RPMI 1640) and 250 μM succinyl acetone (Sigma-Aldrich) for 24 hours, then heme repleted at the indicated concentrations with heme arginate (1 mM hemin, 10 mM L-arginine (Acros Organics) dissolved 1:1 in 0.2 M KOH (Fisher Chemical) pH 8 and 100% ethanol for 24 hours.

### Metacyclic promastigote differentiation and isolation

Promastigotes were seeded at 10^6^ parasites/mL in PGM in T75 flasks. Approximately 5-6 days later, the culture has reached stationary phase and contains ∼70% metacyclic promastigotes, which is assessed morphologically. The culture is spun down at 3000G for 15 minutes. A density gradient is created with the bottom layer containing 20% Ficoll 400 (RPI) in dH2O, the middle layer containing 10% Ficoll in DMEM, and the top layer containing the parasites resuspended in DMEM. Following centrifugation at 3000G for 10 minutes, ∼17 mL of the first phase is transferred to a new tube, washed with DPBS, and metacyclic promastigotes are counted by eye.

### Immunoblotting

Cells were spun down (800G for mammalian cells, 1500G for parasites) for 10 minutes at 4°C. Pellets were resuspended in lysis buffer (20 mM HEPES pH 7.4, 150 mM NaCl, 0.5% triton-X100, 1X protease inhibitor cocktail), and vortexed for 30 seconds to ensure complete lysis. The samples were centrifuged at 11,000G for 15 minutes at 4°C. The protein concentration of the supernatant was determined by the BCA assay (Pierce BCA Protein Assay Kit). Samples were prepared with Laemelli sample buffer containing SDS without heating and electrophoretically separated on a 12% SDS-PAGE gel and transferred to a nitrocellulose membrane. Proteins were UV cross-linked to nitrocellulose membranes and stained with ponceau S solution before incubation in blocking buffer (5% nonfat dry milk in 0.05% tris-buffered saline-Tween 20, PBST) for 1 hour at room temperature. Membranes were incubated overnight at 4°C in blocking buffer containing primary antibodies (anti-HRG1 at 1:500, anti-LHR1 at 1:500, anti-HO-1 at 1:1000, anti-TAT-1 at 1:1000). Following washes with PBST, blots were incubated for 1 hour in horseradish peroxidase (HRP)-conjugated secondary antibodies (goat-anti rabbit IgG secondary antibody at 1:1000, rabbit-anti mouse IgG secondary antibody at 1:1000). After additional washes with PBST, blots were developed using enhanced chemiluminescence (SuperSignal West Pico and Femto, Pierce) and visualized on the Azure Imaging System (Azure). Blots were incubated with 1M NaOH for 5 minutes, washed, blocked again, and subjected to subsequent primary antibody incubations and probing.

### Generation of LHR1 antibodies

LHR1 antibody serum was produced in rabbits using the C-terminus amino acid sequence as an antigen (YDLREDTLEEDALIRLGLIDSGKDKASGSNEPVTLKANC) (Epitomics). Terminal bleeds were collected from 5 rabbits and serum was tested by Western blot analysis to determine antibodies generated with high specificity to LHR1 with low non-specific background.

### Heme quantification

For cell lysates, heme content was measured by adding 12.5 μL of lysate to 487.5 μL of 2M oxalic acid and heated at 95°C for 30 min. A duplicate set of samples was kept at room temperature for normalization. The excitation and emission wavelengths of 400 nm and 608 nm, respectively, were recorded for both sets of samples. Values for the room temperature samples were subtracted from the heated samples, in which heme content was determined by a standard curve of known heme concentrations. Heme measurements were normalized to the protein concentration of the sample as determined by the BCA assay unless otherwise stated.

### Generation of LHR1 SKO Leishmania donovani strain

The LHR1 single knock out (*LHR1 SKO*) strain was generated by targeted replacement via homologous recombination of the LHR1 allele with a hygromycin B phosphotransferase (HYG) cassette. The targeting construct was generated using the multi-fragment ligation method as previously described, with homology arms corresponding to the LHR1 5’ and 3’ UTRs^40^. The targeting construct was linearized with SfiI. Transfection using 10 μg of the linearized targeting construct was performed as previously described^41^. Transformants were plated onto semisolid plates (1X PGM, 1% Agar, 50 μg/mL HYG) and 1 week later, clones resistant to 50 μg/mL HYG were picked. Southern blots were performed to confirm integration of the HYG cassette.

### ZnMP uptake and quantification

Zn (II) Mesoporphyrin IX (ZnMP) (Frontier Scientific) was dissolved in 0.3 M NH4OH and adjusted to pH 8. WT *and LHR1 SKO L. donovani* promastigotes were cultured in HD PGM for 48 hours, then given the indicated heme concentrations for 24 hours. Equal numbers of parasites were seeded into fresh HD PGM and treated with 40 μM ZnMP for 1 hour. An identical set of samples were treated and incubated at 4°C to account for nonspecific ZnMP binding. After 1 hour all samples were collected by centrifugation at 1500G for 10 minutes at 4°C and washed 3 times with ice cold 200 μM bovine serum albumin (BSA) (Sigma) in DPBS. Parasites were collected by centrifugation, resuspended in FACs buffer (5% HI-FBS in DPBS) and mean fluorescence intensity was measured by flow cytometry (LSRII, BD Bioscience in channel V670A). Flow cytometry data was analyzed using Flow-Jo software (Tree Star, Ashland, OR).

### Intracellular parasite quantification

BMDMs plated on coverslips were washed twice with PBS-A (1mM CaCl_2,_ 0.5 mM Mg Cl_2,_ and 0.1% BSA) then infected with metacyclic promastigotes at a multiplicity of infection (MOI) of 5 unless otherwise specified. After the indicated timepoint, cells were washed with twice with DPBS and fixed for 30 minutes in 4% PFA. Coverslips were washed twice with DPBS and then stained with 1 μg/mL DAPI dissolved in DPBS with 0.1% TX-100 for 15 minutes covered from light. Coverslips were washed twice with DPBS, once with dH2O, and then mounted onto slides with ProLong Gold Antifade Reagent (Invitrogen). Slides were visualized under a Ti-32 inverted microscope, and an average of 100 mammalian cells were counted for DAPI positive puncta indicative of intracellular *Leishmania*.

### Live cell imaging

*Rosa HRG1-GFP* BMDMs were infected with WT or *LHR1 SKO L. donovani* metacyclic promastigotes at an MOI of 5. Prior to infection, metacyclic promastigotes were stained with 5 μg/mL Hoecsht 33342 (Thermo Fisher) for 10 minutes. Parasites were then spun down at 3000G for 10 minutes and washed 3 times with 1% BSA prior to infection. BMDMs were infected 1 hour prior to imaging on the Nikon W1 spinning disc, where images were taken every 5-10 minutes for 2-3 hours. Videos were processed and denoised on Nikon NIS-Elements software.

### Animals

All mice were housed in a 12-hour light-dark cycle in the animal facilities at the University of Maryland School of Medicine. Mice were given water tap water and standard laboratory mouse diet ad libitum. Both males and females were used in all studies unless otherwise specified. *HRG1 ^−/−^* mice were genotyped from tail genomic DNA extracts using a custom-ordered TaqMan SNP Genotyping Assays probe (ThermoFisher Scientific) on a Bio-Rad CFX Duet system on post-natal day 21 (P21). Townes sickle mice were genotyped from peripheral blood collected in hematocrit tubes. Blood was mixed with cysteamine solution and blotted on a Titan III cellulose acetate plate (Helena Laboratories). After globins were separated by electrophoresis, the gel was stained with Ponceau S for 10 minutes, destained with 7% acetic acid, and fixed with methanol. WT mice refer to wild-type littermates of each mouse strain. The Institutional Animal Care and Use Committee at the University of Maryland School of Medicine approved all subsequent protocols involving these animals (IACUC Animal Study Protocol 1022006).

### *In vivo* infections

Metacylic promastigotes were isolated as described and resuspended in DPBS. 8–12-week-old mice were anesthetized under 2.5% isoflurane (VetOne). Once mice became unresponsive to toe pinch, the number of parasites indicated was injected retro-orbitally. After 6 to 10 weeks, mice were euthanized using a sub-lethal dose of ketamine/xylazine, followed by cardiac perfusion by DPBS. Prior to perfusion, whole blood samples were collected. Tissues were harvested for subsequent analysis.

### Parasite load analysis

Pieces of spleen or liver were weighed and then snap frozen in liquid nitrogen. Tissues were incubated overnight at 65^°^C in digestion buffer (50 mM Tris HCl pH 8, 25 mM EDTA pH 8, 100 mM NaCl, and 1% Triton-X100, ProtK (25 μg/mL)). Genomic DNA was isolated as previously described ^42^, and diluted to 100 ng/μL. Genomic DNA qPCR was performed using primers against *Leishmania* housekeeping gene ubiquitin hydrolase (UBH) ^12^ 5’ CAA CCA GTC CGA CGT GCC CT and 3’ GGC GAC GTC TTT CTG CAGG using a known quantity of amastigotes as a standard curve. Parasite numbers were fit to the standard curve and calculated per mg of tissue or per whole tissue.

### Heme and Hemozoin estimations

Heme and hemozoin extractions and estimations were performed as previously described using perfused spleens ^10^. Heme concentrations of the pellet and combined wash fractions were determined by pyridine hemochromogen spectra methods ^43^. Total heme (nmol/spleen) in each fraction was calculated by multiplying total heme (nmol/mg tissue initially homogenized) with the total weight of corresponding organ. Total heme in the supernatant and washing fractions were combined as non-Hz heme. Total heme in the pellet is Hz heme.

### Generation of transgenic L. donovani strains

For the generation of *BREP L. donovani*, the open coding sequence of BREP was codon optimized for expression in *Leishmania* using the IDT codon optimization tool (IDT DNA) and synthesized (Twist Bioscience). The BREP coding sequence was subcloned into pRP-M expression vectors ^27^ using HindIII and XbaI sites. Transfections of *L. donovani* promastigotes were performed as previously described ^44^ and clones resistant to 25 ug/mL neomycin were picked. Sequence was confirmed by whole genome sequencing. For the generation of the rescue strain, *LHR1 SKO/LHR1 mNeongreen (mNG)* the targeting construct containing LHR1-mNG-puromycin cassette was linearized with AvrII. Transfection using 10 μg of the linearized targeting construct was performed as previously described^41^ in *LHR1 SKO* parasites and clones resistant to 15 ug/mL puromycin were picked. An identical plate with 50 ug/mL hygromycin was also plated and transformants were screened for mNG expression and sensitivity to hygromycin, indicating that the hygromycin cassette had been replaced by *LHR1 mNG*. To generate the rescue strain expressing *LHR1-T2A-mSca*rlet from the ribosomal locus, LHR1-T2A-mScarlet was synthesized (Twist Bioscience) and subcloned into pRP-M expression vectors using SfiI sites. Transfections were performed as described above using 10 μg of targeting construct which had been linearized with AvrII, and clones resistant to 25 ug/mL neomycin were picked.

### In vivo imaging

Mice were anesthetized with 2.5% isoflurane and injected with 1 umole/Kg DTZ-PEG10K retro-orbitally. Immediately after DTZ administration, mice were put into the Xenogen IVIS-200 (Spectral Instruments Imaging) with their noses positioned into a manifold for constant isoflurane administration throughout the imaging. Images were acquired every minute for 3 minutes using the bioluminescence feature (no excitation and open emission collection). Mice were imaged weekly throughout the duration of the infection, returning to normal housing conditions between imaging sessions. Quantification of luminescence signal was performed on Spectral Imaging Software.

### Cytokine Assay

Mice were anesthetized with a sub-lethal dose of ketamine/xylazine followed by trans cardiac profusion with DPBS. Organs were removed, weighed, and flash frozen in liquid nitrogen. Tissues were lysed in tubes containing lysing matrix C beads (MP Biomedicals) and ProcartaPlex Cell Lysis Buffer (Invitrogen) using the FastPrep-24 5G bead beating grinder and lysis system (MP Biomedicals) for 30 seconds at 6.5 m/s. Tubes were centrifuged at 10,000G for 10 minutes at 4^°^C to remove bubbles. The supernatant was transferred to a new tube which was centrifuged at 16,000G for 10 minutes at 4^°^C. The supernatant was transferred to a new tube which was centrifuged at 20,000G for 10 minutes at 4^°^C. Protein concentration of the post 20,000G supernatant was determined by the BCA assay, and samples were diluted to 10 mg/mL in DPBS.

Cytokine concentrations were determined using the ProcartaPlex Mouse Immune Response Panel 64-Plex (Invitrogen)). The assay was quantified on the Luminex200 (R&D systems). Normalized concentrations were calculated using the ProcartaPlex Cloud platform (ThermoFisher).

### Flow Cytometry

Myeloid cells from the spleen were analyzed by flow cytometry. Single cell suspensions were washed and incubated on ice for 10 minutes in FACS buffer (5% HI-FBS in DPBS) with 0.25 ug of the following anti-mouse antibodies: anti-F4/80-BV421 (123131, Biolegend), anti-CD11b-BUV496 (364-0112-80, CytekBio), anti-CD11c-BB115 (565586, BD Bioscience), anti-Ly6C-BUV805 (755202, BD Bioscience), anti-Ly6G-BV785 (127645, Biolegend), anti-MHCII-BV510 (107636, Biolegend). Samples were run on the Aurora 5 (Cytek). Results were analyzed using Flow-Jo software (Tree Star).

